# Sensitivity to color spectra in Florida lancelets: a photobehavioral assessment

**DOI:** 10.64898/2026.12.14.774086

**Authors:** Ethan G. Staats, Dimitri D. Deheyn

## Abstract

Cephalochordates, also known as lancelets or amphioxi, are invertebrates used extensively as models for chordate and vertebrate evolution and developmental biology. However, studies of lancelet behavior and ecology remain comparatively rare. Amphioxi are mostly shallow-water, benthic, psammophilic, filter-feeders on phytoplankton, and can occur in dense aggregations, where they can be exposed to intense sunlight. As such, the light environment is critical to their biology. Using photobehavioral experiments with Florida lancelets, we assessed whether lancelets can sense and react differently to different spectral wavelengths, and show preference for environments differing by the color of ambient light. In one set of experiments (photoreactivity), we exposed specific body parts of specimens to discrete beams of narrow spectral-bands within the visible-light range, and quantified lancelet reaction (body movement). For most body parts, green photostimulus (λ_max_ = 541 nm) induced the greatest photoreaction, yet for the oral cirri, this was true for blue photostimulus (λ_max_ = 448 nm). Another set of experiments (phototaxis) assessed whether lancelets show preference with respect to ambient spectral environments. Lancelets were most active when placed under green illumination (λ_max_ = 512 nm), and thus most likely to move out of it. This study is the first to report photosensing of different colors in amphioxus, especially making the distinction between green and blue light. The data are discussed considering the little known about the light-sensing tissues and organs for these organisms, while also considering that lancelets are brightly fluorescent.

## INTRODUCTION

Sensing and responding to light, photosensing and photobehavior, respectively, are critical biological properties at the base of organismal biology and ecology, with broad relevance to species’ interactions with their biotic and abiotic environments [1,2]. Photosensing and photobehavior can be grouped into two subcategories that usually co-occur within the same organism: ocular and extraocular processes [3,4,5]. Ocular photosensing and photobehavior (i.e. sight or vision, mediated by eyes and eye-homologs) is usually associated with active inspection of the surrounding environment for detecting possible resources and threats (usually following neuro-physiological integration of cues), and subsequent behavioral reaction. Extraocular photosensing and photobehavior (i.e. non-visual, mediated by non-eye body parts) is usually associated with more passive detection of the environment for regulating phenologies such as circadian and circannual rhythms. One striking example of extraocular photosensing is the ability of certain organisms to mimic the color (and sometimes shape) of their background for camouflage [6,7,8].

Cephalochordates (Cephalochordata), also known as lancelets or amphioxi, are a group of globally distributed, shallow-marine invertebrate chordates. They are hypothesized to be representative of the last common ancestor among chordates, and representative of a transitionary group between invertebrates and vertebrates [9,10,11]. As a result, lancelets are well-studied models for the genetics, morphology, and development of chordate and vertebrate evolution. In contrast, study of lancelet behavior and ecology is comparatively rare. Ecological research has mostly related to surveys of population distributions [12,13,14,15,16,17,18,19,20], population structure [21], the relevance of lancelets to conservation [22,23], growth and development in specific contexts [24,25,26], and to respiration [27]. Behavioral research has related to feeding [28], spawning [29], movement mechanics [30], and to sensory reactions to various stimuli, including light [31,32,33,30].

In 1906, Parker [31] reported experiments where adult lancelets were sensitive to broad-spectrum sunlight photostimulation on the tail and on the head, but not very sensitive on the middle of the body. The author also reported that full-bodied lancelets stimulated by broad-spectrum light (to mimic sunlight) moved away from the light source, and that this sensitivity was not lost in the anterior when individuals lancelets were cut in half (photosensing thus occurs in the front end of the animal). Later, Parker (1908) [32] built upon these experiments and reported that adult lancelets were sensitive to sunlight even when its infrared component was filtered out. The sensitivity to sunlight absent of infrared radiation was low on the anterior of the body, and higher on the posterior, contradicting Parker’s (1906) findings. Mark and Crozier (1917) [33] expanded on Parker’s studies by performing “microscopic” photostimulation on “practically every portion of the body” of lancelets “thoroughly anesthetized in the integument”. The authors reported [33] reaction to photostimulus on the ventral half of the nerve cord, and suggested that lancelets’ photoreceptors are not in their skin, but deeper in tissues, where the anesthetic was not acting. Later, Stokes and Holland (1995) [30] stated that the frontal eye in Amphioxus contributes to larval orientation in the water column while hovering. However, Lacalli (2004) [34] challenged that possibility, citing that larvae rotate as they swim, and so the frontal eye has no fixed orientation from which to direct swimming relative to the light source.

Research by Parker (1906; 1908) [31,32], Mark and Crozier (1917) [33], and Stokes and Holland (1995) [30] represent the fundamental framework of experimental knowledge regarding lancelets’ *in vivo* sensing and response to light. Yet, more recently, Gomez *et al.* (2009) [35] and Nasi and Gomez (2009) [36] demonstrated *in vivo* electro-physiological responses to light stimulation (λ_max_ = 470 nm) using sensory cells isolated from neural tubes excised from adult lancelets. These studies demonstrated the cellular capacity of Amphioxus to sense blue light. However, they did not relate the findings to lancelet organismal biology or ecology. Overall, studies so far agree on little regarding the photobiology of lancelets; only that lancelets do react to broad-spectrum visible light (i.e., white light), while specific behaviors, and reactions to specific wavelength regions (i.e., “colors”) of light remains unresolved.

Lancelets have both ocular and non-ocular photosensory organs. The lancelet frontal eye (the only ocular photosensory organ in the lancelet body, and homologous with the paired eyes of vertebrates [37,38] is located in the dorsal anterior of adults). It consists of a pigment cup, two transverse rows of ciliary photoreceptor cells, and neurons [34,39]. The first row of photoreceptor cells expresses C-opsins 1 and 3, validating the light sensing capability [38]. The function of the frontal eye is assumed visual, given its homology to vertebrate eyes, but the organization of the photoreceptor cells makes it unlikely that this structure can generate even 2-dimensional images [34]. Consequently, truly visual function (associated with the formation of an image) remains questionable.

Lancelet non-ocular photosensors include the Joseph cells and Hesse organs, and the lamellar body. The Joseph cells and Hesse organs are rhabdomeric, microvillar, single-cell photoreceptors, distributed along the dorsum where they are associated with small nerves [34,35]. Both the Joseph cells and Hesse organs express melanopsin as their photopigment [40], with action spectra that peak in the blue region (λ_max_ = 470 nm). These photosensing structures represent a chordate example of invertebrate-like photoreceptors [35,36,41,42]. The lamellar body, the lancelet homolog of the vertebrate pineal line, is a body of lamellae that elaborates from cilia of suggested-photosensory neurons in the dorsal anterior, sitting just behind the frontal eye [34]. The photoreceptor molecules expressed in the lamellar body, if any, are unknown. In vertebrates, the pineal line contributes to regulating phenologies. In lancelets, however, the lamellar body’s function is still unknown.

The repertoire and characterization of sensory organs in lancelets is still unfolding and a growing field of research. Recently indeed, Holland and Holland (2024) [43] described Rohde-like cells, representing possible photoreceptors in the tail-tip of lancelets, which is consistent with long-standing observations of lancelet reactivity to photostimulus on the tail (e.g., [31]).

Within this context, many unanswered questions remain on what parts of the lancelet body are sensitive/reactive to light, and on the spectral specificity of those body parts. Therefore, the goal of this research was to resolve the photosensitivity of amphioxus, especially with regards to spectral colors. Using Florida lancelets, we quantified bodily reactions to directed photostimuli, preferences for ambient light environments, spectral absorption by some known photoreceptor organs. These photobehavioral data were interpreted within the context of cephalochordates being prevertebrate-models for chordate biology, including light sensing and vision [44,45,46], and discussed with regards to the little of what is known about the ecology of lancelets, especially with regards to their photobiology and native light environment. Discussion also considered the fact that lancelets exhibit strong native biofluorescence due to a variety of Green Fluorescent Proteins (GFPs), which has been hypothesized to play a role in photoreception [47].

## MATERIAL AND METHODS

Individual Florida lancelets (*Branchiostoma floridae* Hubbs 1922) used in this study originated from the multigenerational laboratory research colony of the Dr. Linda Z. Holland Lab at Scripps Oceanography. This colony was kept under controlled conditions for generations and thus the specimens we used were not collected from the field in Florida, where they were originally from. The advantage was that life condition and life history were pretty much consistent across all individuals, being on a LD 14:10 hrs artificial diel cycle, and fed *ad libitum* with a multiple-species algal mixture, also grown in laboratory [48]. Consequently, this reduced possible inter-individual variability associated with past experiences of light exposures. Across our study, individual lancelets were selected and tracked to avoid pseudo-replication within treatments (and limit the possibility of experimental fatigue and/or habituation).

The photobehavior response of Amphioxus to colored light was assessed in two series of experiments. *Photoreactivity Assays* were used to quantify the reaction of individuals when one of their body parts was briefly exposed to narrow light beams of different spectral bands (directed “colors”). *Phototaxis Assays* were used to quantify the behavioral preference of individuals toward or away from environments that were illuminated with different ambient spectral profiles (diffused “colors”).

### Photoreactivity Assays

This experiment consisted of exposing different body parts of whole, live, non-anesthetized, individual lancelets to beams of light of different colors and record their bodily reaction. We tested up to eight different colors (Table 1) independently. Different colors were generated using interference bandpass filters (SALVO Technologies Inc., Florida, USA) applied to a white light source (HL-2000-FSHA Halogen Light Source; Ocean Optics, Florida, USA). Color treatments were equalized for photon energy across treatments by combining neutral density filters and a diameter aperture applied to the white light source. The light stimulus was delivered to individual lancelets through a 600 μm optical fiber (UV-VIS-NIR), targeting specific body parts.

**Table 1.** Quantitative descriptions of photostimulus and phototaxis experimental light treatments. Our experimental intensities were roughly 3% (photoreactivity stimulus) or 17% (phototaxis environment) of the global Solar Constant of ∼136,100 μW/cm^2^, but were limited by the maximum intensity achievable through the violet filter or the red light emitting diodes.

| **TREATMENT COLOR** | **SPECTRAL PEAK (nm)** | **FULL WIDTH AT HALF MAX (nm)** | **INTENSITY (μW/cm<sup>2</sup>)** |
|---|---|---|---|
| **PHOTOREACTIVITY STIMULUS** |  |  |  |
| violet | 405 | 15 (398 to 413) | 4259 (25) |
| blue | 448 | 14 (441 to 455) | 4245 (98) |
| marine-blue | 480 | 24 (465 to 489) | 4280 (99) |
| green-blue | 510 | 10 (506 to 516) | 4258 (14) |
| green | 541 | 18 (532 to 550) | 4241 (57) |
| yellow-green | 572 | 18 (563 to 581) | 4226 (86) |
| orange | 587 | 23 (572 to 595) | 4241 (145) |
| red | 671 | 17 (660 to 677) | 4218 (236) |
| **PHOTOTAXIS ENVIRONMENT** |  |  |  |
| blue | 464 | 20 (454 to 474) | 23745 (263) |
| green | 512 | 32 (496 to 528) | 23298 (372) |
| red | 629 | 17 (619 to 636) | 23532 (255) |

The tip of the optical fiber (the stimulus beam source) was underwater when activated, <1 cm from the live individual lancelet, so that the beam diameter of the light stimulus was ∼1 mm on the body. An articulated arm with holding clamps was used to keep the optical fiber beam source precise and steady consistently across individual lancelets. The lancelets were each placed in their own petri dish (150×15 mm, called “arenas” hereafter) that was lined up with black tape and filled up to the 10 mm line mark of the dish with fresh filtered sea water. The arenas were not moved during the experiment.

These assays were performed in a dark room, with lancelets let to acclimate to their arenas for 20 mins prior to the start of the experiment. The assays were coincident with the end of the dark phase of the lancelets’ diel cycle. We tested one body part at a time, and the order of color stimuli was selected randomly. The duration of each stimulus lasted 1 s (constant illumination beam). A dark phase of 2 mins was set between stimuli for each individual. Upon stimulation, the bodily reaction of the specimen was recorded. We did not have a camera sensitive enough to clearly record the reactions in darkness, and as such the observations were all *de visu*, with the observer dark-acclimated for 10 mins prior to the assay.

We distinguished four quantifiable bodily reactions from the lancelets in response to an experimental light stimulus (Fig. S1): (1) Swimming away in either direction, which resulted in significant displacement within the arena; as well as three other reactions that did not result in significant displacement within the arena; (2) Producing a slow body undulation; (3) Curling of the whole body; (4) Twitching the body that sometimes resulted in the animal rolling over from one side to the other. Otherwise, lancelets were considered to not show visible reaction to light stimulation.

We stimulated individual lancelets on five body parts (the frontal eye, oral cirri, metapleural folds, caudal fin, and pharynx) that were easy to locate in the dark, and to target individually with the light beam (Fig. S1). For the frontal eye, the visual structure in lancelets, we used eight different color stimuli to refine better the spectral range sensitivity. For the oral cirri, metapleural fold, caudal fin, and pharynx, which are not considered “visual”, we used only the blue, green, and red color stimuli, which are the fundamental spectral channels. As experimental control, the same assays were performed with broad-spectrum white light, and without any light at all (dark).

### Phototaxis Assays

The behavioral tendency of Amphioxus to move toward or away from, and to move within an environment with a particular color of ambient light was tested considering three colors of ambient light (red, green, blue) and a dark (no ambient light) control. A suite of 8 paired combinations was tested (Table 1). The light environments were generated using light-emitting diode strips (Lumoonosity waterproof light emitting diode strips; Wen Li, Guangzhou, China) and equalized for light intensity using pre-programmed settings combined with shade cloth (the light source was only from above).

The experiments took place in black-lined 40 L (50×26.5×30 cm) aquaria (“tanks”), filled with fresh filtered sea water (37 L, thus generating a water column of 28 cm), and divided in half by a black-plastic divider sheet. The divider (26.5×30 cm) separated the halves of the aquarium, except for an open rectangular passage that was 20 cm wide and 5 cm high from the bottom. This was the only space of signal passage between the two sides, allowing some seawater exchange as well as some limited light diffusion across sides. Each side of the aquarium was independently illuminated with ambient colored light, creating separate color-illuminated sides in a paired-choice design, between which organisms could swim to/from via the bottom passage.

The phototaxis experiments took place in a dark room, with lancelets acclimated, in dark, for 20 mins to their tank environment prior to start (when lights were turned on). We presented the order of the paired-choice colored environments randomly across replicates. The experiments were coincidental with the light phase of the lancelets’ diel cycle, during which they actively feed. As such, 100 mL of mixed live phytoplankton culture was added to each side of the tanks at the onset of the experiments to prevent stress from starvation, which can start if individuals go without food for several hours (L. Z. Holland, pers. comm.).

Each replicate (n = 10) used 10 individual lancelets, 5 per side at experiment start. In a first series of experiments (Fig. S2), individuals in each side were counted after 8 hrs (thus at the end of the experiment, with no monitoring during the experiment). In a second series of experiments (Fig. S3), time-lapse imaging with GoPro Hero Black cameras (GoPro Inc., California, USA) was used to record individual position and movement over time during the experiment (one GoPro in wide-angle viewing mode was mounted inside each side of the tank). Movement over time was quantified to assess whether different ambient light environments triggered differences in activity and side switching to another ambient light condition. This time analysis was done only for the green:red and green:dark paired-choices as these were the only pairs that showed significant difference in the first phototaxis experiment. We could not see from the recording in the dark side of the green:dark pair and thus could only report activity from the green side. For each individual, position was recorded every 5 mins from the time-lapse series of images. The data thus showed the number of individuals on each side, as well as (in the green:red pairing) frequency of individual movement by displacement.

In a third series of experiments (Fig. S4) we quantified movement, by displacement, across time in order to assess whether lancelets that were observed immobile might have stopped moving because of acclimation or exhaustion. We quantified movement from the green:red pairing again, using time-lapse series images taken every 5 mins, and for the last 90 mins of the experiment the color sides were switched. Any movement of the Amphioxus resulting from this change thus indicated that the individuals were not exhausted.

### Photosensory cell spectral properties

Spectral absorbance was measured *in vitro* from isolated photosensory organs. This was done using a PARISS® hyperspectral imaging system (LightForm Inc., North Carolina, USA) that was mounted on an inverted Nikon80i (Nikon Instruments Inc., Florida, USA) and using a Xenon white light as an illumination light source. The PARISS® system provides each pixel of a digital image with spectrophotometric data, allowing spatially precise spectral analysis of spectral properties. Absorbance was calculated from transmittance through isolated sensory cells (i.e., Joseph cells), as well as paired sensory cells and accessory pigment cells (i.e., pigmented ocelli, or Hesse organs), as reported in the literature [35,49]. After anesthesia of individuals using 10% MgCl_2_ solution in filtered sea water, individual lancelets were dissected for excision of the neural tube tissue, followed by an enzymatic digestion sin Pronase protease solution (750 units/mL) for 50 mins, at 22 °C. The digestate was then washed 3×20 min at 22 °C in a solution of 4% fetal bovine serum reconstituted in filtered sea water (FBSFSW), gently mechanically triturated in FBSFSW, on ice, in a plastic mortar (1.5 mL centrifuge tube) using a glass pestle. Then, 100 μL of this tissue solution was mounted on a microscope depression-slide under a cover slip for spatially-resolved spectral absorbance analysis of individual sensory cells. Spectral measurements were always done within 3 hrs of the cell dissociation process.

Under 60x magnification, we were able to measure transmittance through isolated Joseph cells and from the Hesse organs. The transmittance measurements were taken within the section of the sensory cell described to have the light-absorbing microvilli [35,50]. The absorbance spectra were calculated relative to background spectra, measured from near the point of interest on the same microscope slide. In the case of the Hesse organs, we also measured transmittance through the accessory pigment cells (i.e., pigmented ocelli) of the Hesse organs, as observed and described by previous authors [35]. These pigment cells measurements were used as reference spectra to adjust and uncouple the absorbance from just the sensory cells alone (pigment cells are indeed intimately associated with the sensory cells of the Hesse organs, and affecting their photosensing properties). Signal-to-noise ratios were calculated based on mean intensity per-wavelength measured within the Full Width Half Max (FWHM) of the absorbance spectra from the sensory cells relative to the standard deviation of the noise (per-wavelength intensity within a spectral band of equal width to the FWHM, but in a non-absorbing region of the calculated spectrum).

### Native environment spectral properties

The population of origin for the Dr. Linda Z. Holland Lab research colony was Tampa Bay, Florida. Florida lancelets are native to the Gulf of Mexico, where individuals can be found between <1 m down to 120 m depth, sometimes occurring in dense populations with >200 individuals/m^2^ [12,14]. Ambient light spectra from this environment (VIIRS data) were obtained from the SEABASS database [51].

### Statistical analysis and data presentation

Descriptive statistics, specific statistical analyses, as well as graphs for data visualization were made using JMP Statistical Software (SAS Institute, North Carolina, USA). Data were processed for non-parametric analysis and differences of treatments were tested for significance (p<0.05) using Kruskal-Wallis test, Chi-Square test, or Z-test. Text and tables of the manuscript were generated in word processor (Google Inc., California, USA).

## RESULTS

### Photoreactivity Assays showed the importance of green and blue light

Snapshot of our study showed that lancelets reacted differently to different colors, and differently to stimulus on different body parts. In general, photoreactivity peaked for the green spectral stimulus, while it decreased towards color stimuli in the blue (shorter-wavelength, more electromagnetic energy) and in the red (longer-wavelength, less electromagnetic energy). For the oral cirri, however, photoreactivity was similar for both green and blue stimuli. With respect to body parts, photoreactivity was greatest for the frontal eye, followed by the oral cirri and then the metapleural folds (Fig. 1).

**Figure 1.**
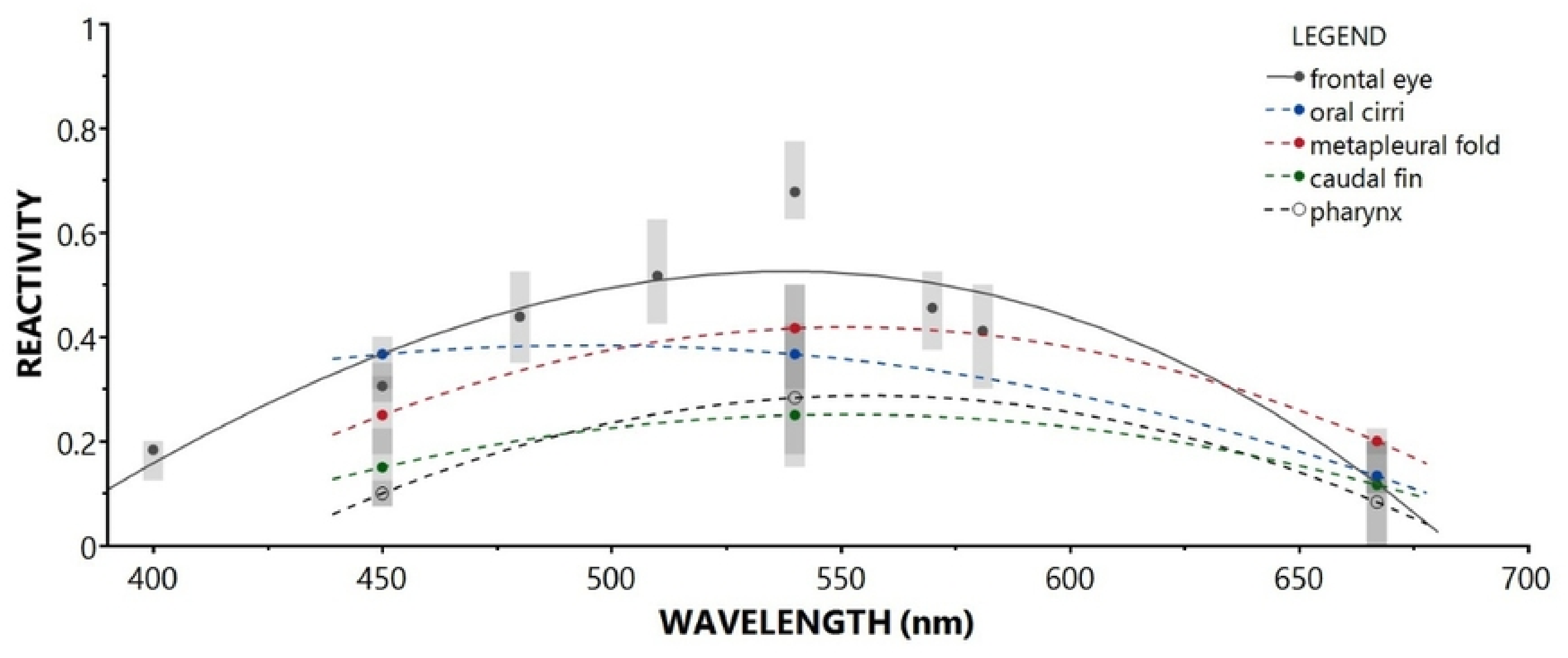
Photoreactivity to colored light stimulus for various body parts of Florida lancelets. Means (circles) and interquartile ranges (grey boxes) of photoreactivity to discrete stimulations (from 405 nm to 671 nm) across the visible range of light, with corresponding trendlines. Florida lancelet photoreactivity was greatest to green light (λ_max_ = 541 nm) across body parts, except for the oral cirri for which reactivity was greatest to blue light (λ_max_ = 448 nm).

The differences observed between the blue, green, and red photoreactivity were significant for the frontal eye (Kruskal-Wallis test: n = 9; DF = 2, ChiSq = 22.509, p < 0.0001) by being 37% greater for green stimulus than for blue (Z-test: Z = 3.592, p = 0.0003), 55% greater for green stimulus than for red (Z-test: Z = 3.579, p = 0.0003), and 18% greater for blue stimulus than for red (Z-test: Z = 3.285, P = 0.0010). A similar profile was observed for the metapleural folds (Kruskal-Wallis test: n = 6; DF = 2, ChiSq = 9.364, p = 0.0093) with the photoreactivity being 17% greater for green stimulus than for blue (Z-test: Z = 2.142, p = 0.0322) and 22% greater for green stimulus than for red (Z-test: Z = 2.792, p = 0.0063). There was no significant difference in induced photoreactivity between blue and red stimuli for the metapleural folds.

Photoreactivity for blue, green, and red stimuli showed strong tendencies of differences that however were not statistically significant for the oral cirri (Kruskal-Wallis test: n = 3; DF = 2; ChiSq = 5.708; p = 0.0576), with lancelets reacting about 37% of the time to blue, about 37% of the time to green, and about 13% of the time to red. A similar outcome was found for the caudal fin (Kruskal-Wallis test: n = 6; DF = 2; ChiSq = 5.251; p = 0.0724), with lancelets reacting about 15% of the time to blue, about 25% of the time to green, and about 12% of the time to red. The analysis for the pharynx followed the same pattern (Kruskal-Wallis test: n = 6; DF = 2; ChiSq = 5.359; p = 0.0686), with lancelets reacted about 10% of the time to blue, about 28% of the time to green, and about 8% of the time to red (Fig. 1).

### Phototaxis Assays showed that green illuminated environments generated movement

When given paired choices, individual lancelets were more likely to choose red-illuminated, dark, and blue-illuminated environments over green-illuminated environments (Fig. 2). When paired with a green-illuminated environment, individuals chose a blue-illuminated environment about 53% of the time, which was significantly different from a random distribution (Chi Square: DF = 6, ChiSq = 16.000, p = 0.0138). When paired with a green-illuminated environment, individuals chose a red-illuminated environment about 62% of the time, which was significantly different from a random distribution (Chi Square: DF = 6, ChiSq = 14.571, p = 0.0239). When paired with a green-illuminated environment, individuals chose a dark environment 59% of the time, which was significantly different from a random distribution (Chi Square: DF = 6, ChiSq = 12.667, p = 0.0486).

**Figure 2.**
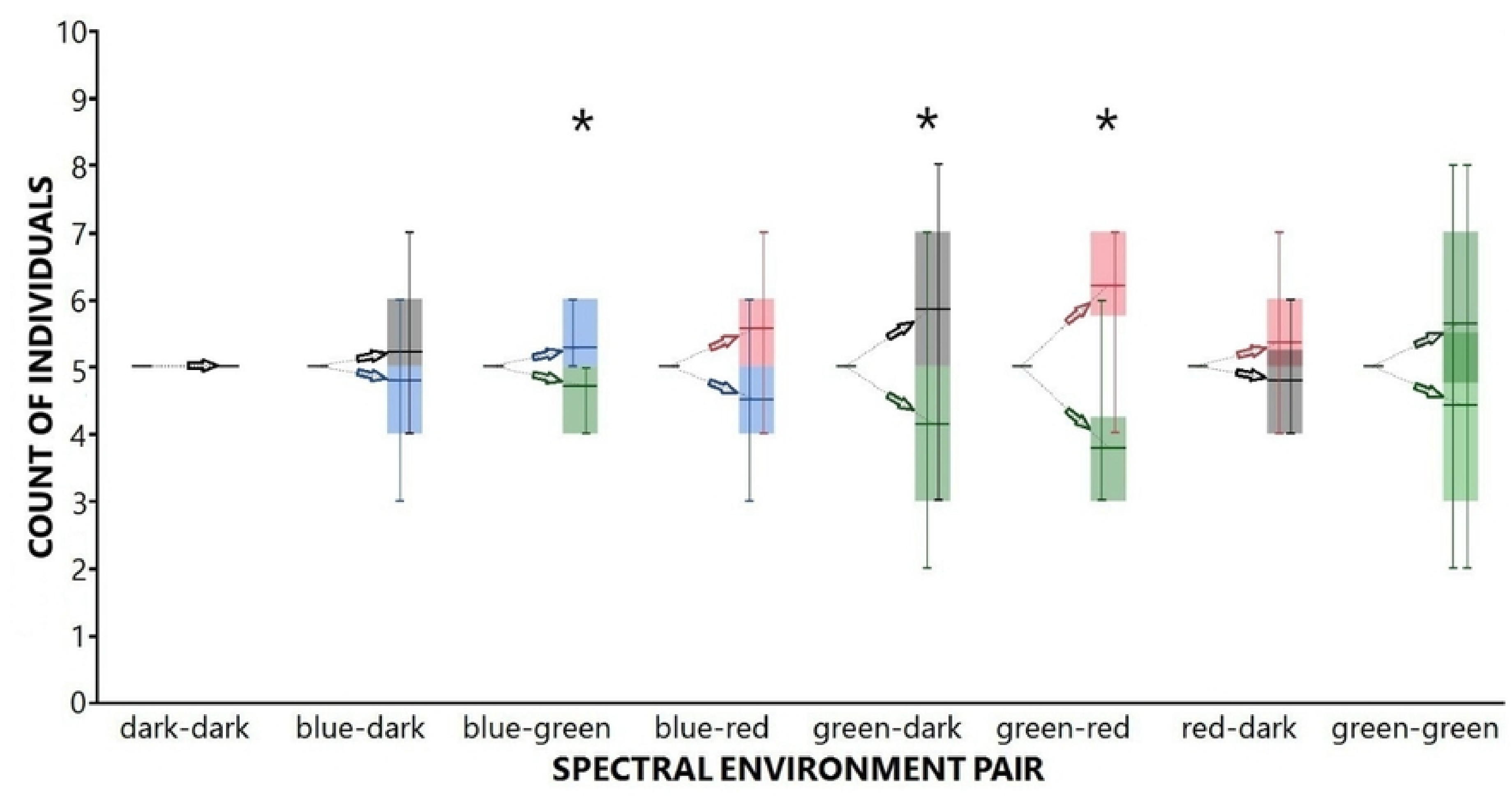
Phototaxis of Florida lancelets between paired colors of ambient light. Means (colored segment), interquartile ranges (colored boxes), and full ranges (colored error bars) for counts of individual lancelets per spectral-environment choice, all starting with an equal distribution of 5 individuals per ambient color environment (left segment mark on each pair). Lancelet distribution by the end of the experiment was, for the blue-green, green-dark, and green-red pairs, significantly different (*) from a random distribution.

When assayed for displacement activity, lancelets in red-illuminated environments showed 33% decreased activity relative to lancelets in green-illuminated environments, which was significantly different (t-test: DF = 57, t = -2.180, p = 0.0167) (Fig. 3). When assayed for possible exhaustion, lancelet activity increased by 60% when switching from red to green illumination, which was significantly different (Wilcoxon, pairwise comparison: n = 10; Z = 2.601; p = 0.0091). In contrast, lancelet activity did not increase significantly when switching from green to red illumination (Wilcoxon, pairwise comparison: n = 10; Z = -1.060; p = 0.2890) and actually decreased slightly (Fig. S5).

**Figure 3.**
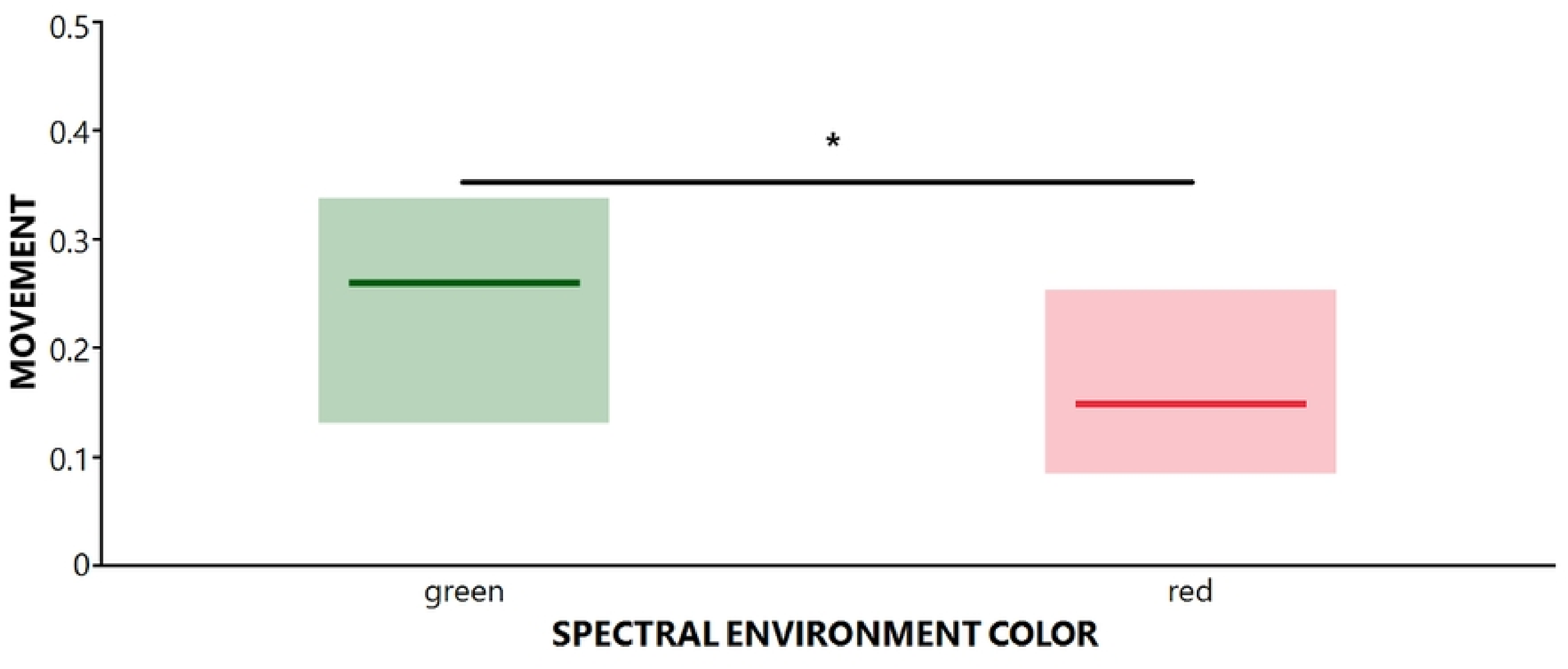
Florida lancelet activity in different-color spectral environments. Medians (colored segments) and inter-quartile ranges (colored boxes) for activity in lancelets, compared between green-illuminated and red-illuminated spectral environments. Activity is expressed as number of movements per individual per 1 hr. The activity is significantly greater in green environments (*).

### Photosensory cell spectral properties showed the ability for Amphioxus to sense color

The Joseph cells (n = 9) showed spectral absorbance at λ_max_ = 480 nm, whereas the Hesse organs’ sensory cells (n = 9) showed spectral absorbance at λ_max_ = 469 nm (Fig. 4). Absorbance spectra were broad, with FWHM = 64 nm for the Joseph cells, and FWHM = 56 nm for the sensory cells of the Hesse organs (Table S1).

**Figure 4.**
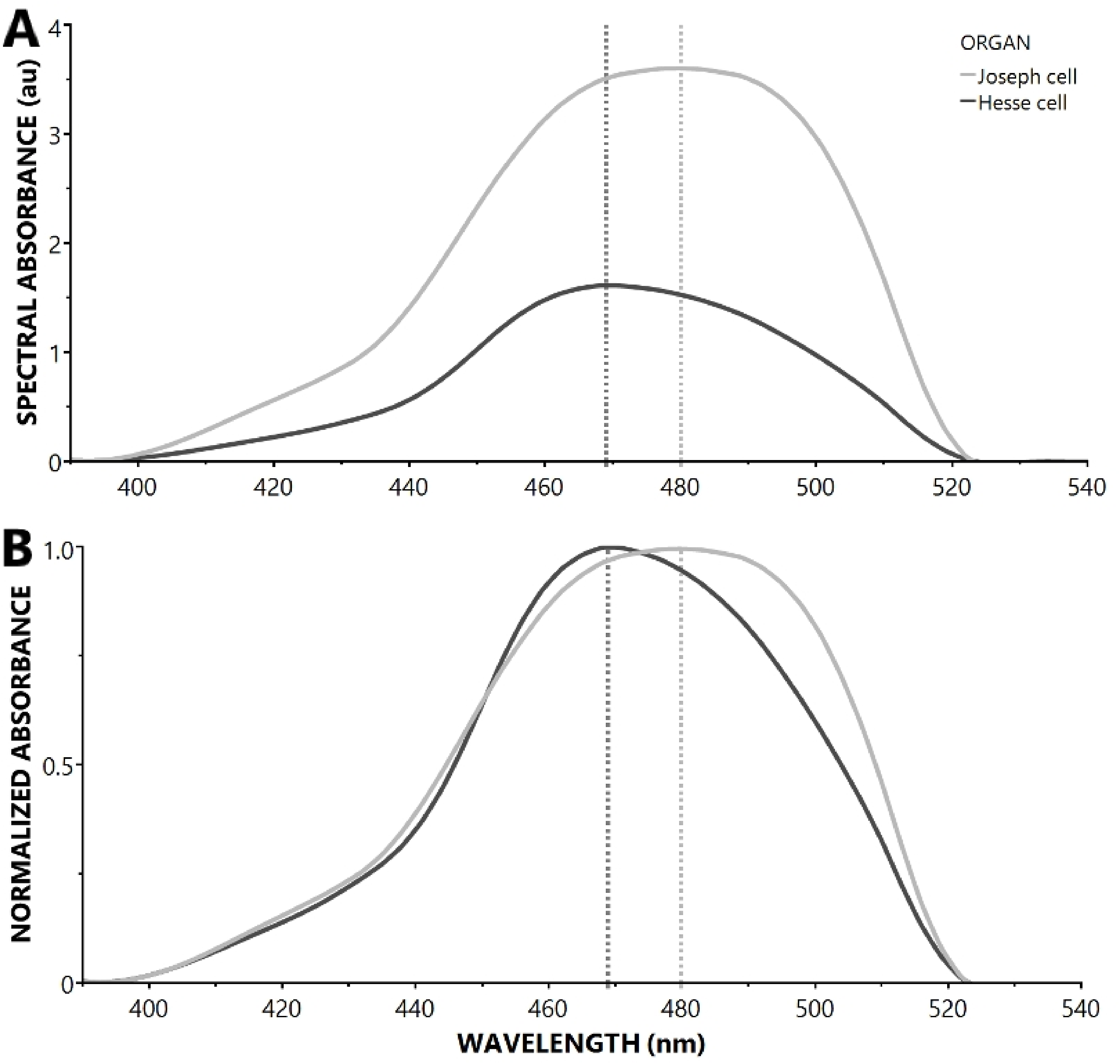
Absorbance spectra for Joseph cells and Hesse cells isolated from Florida lancelets. (A) Raw spectra showing absorbance for the Joseph cells 2.2 to o 2.4 times greater than that for the Hesse cells. (B) Normalized spectra showing the slight shift in absorbance spectra, being 480nm (FWHM = 64nm) for Joseph cells as the light gray, vertical dotted line, and 469nm (FWHM = 56nm) for Hesse cells as the dark gray, vertical dotted line.

### Native environment spectral properties showed blue-green ambient properties

The spectral environment at 2.0 m depth (n = 6) showed an ambient peak at λ_max_ = 489 nm, shifting blue with greater depth, to λ_max_ = 471 nm at 10.0 m (n = 6), and λ_max_ = 449 nm at 40.0 m (n = 6) (Fig. S6; Table S2).

## DISCUSSION

Research on the photobiology of cephalochordates is from decades to over a century old, only few in number, and often contradictory or technically incomparable across studies. For example, Parker (1906; 1908) [31,32] found that in his experiments the anterior of lancelets was the most sensitive, but that the tail was weakly sensitive, and that this was in contrast with previous work that claimed the opposite. Likewise, the “middle of the body” was first described to be not sensitive to light [31], while later [33] photosensitivity was observed from the ventral side of the nerve cord. These variable findings could result from inconsistent definitions of lancelets “reacting”, inconsistent definitions of body parts or regions, inconsistent capacities of experimenters to reliably distinguish reaction, differential sensitivity across different species or across individuals maintained in different living conditions, or a combination of these. In addition, until our present study, all studies were done using broad-spectrum light only (white light for the most part). Our contribution thus provides the first color sensing assessment for lancelets.

In this context of variability in historical knowledge on this topic, the discussion presented here could sometimes appear somewhat speculative as data are interpreted considering knowledge from vertebrates from the most part. This word of caution however is a good incentive to push for further studies on this topic knowing the invertebrate-vertebrate bridge position Amphioxus occupies in an evolutionary context.

### Green and blue light are both important for the spatial distribution of lancelets in the environment

Lancelets were most reactive to green light for the frontal eye (the vertebrate-eye equivalent) and for all the other body parts tested, except for the oral cirri that were sensitive to blue light. Such anatomical separation of color sensitivity is interesting to interpret considering the biology of lancelets. *In situ*, lancelets are fully immersed in sand, with an inclined angle, so that the oral cirri (which are anatomically “ventral”) actually face upward towards the water column and in the water flow, to catch food. By doing so, the frontal eye (which is anatomically “dorsal”) now sits facing downward towards the sand. Because the frontal eye sits immediately posterior to a black pigment spot [45], this spot seems to shield the frontal eye from the direct downwelling light, thus exposing it more to light scattered from the surrounding bottom seafloor. This highlights how different organs in Amphioxus can be used to sense contrasting directions of light paired with contrasting spectral profiles.

Interpretating the biological advantages behind sensing both green and blue light for a mobile filter-feeder like amphioxus is open to discussion. One can consider that in shallow coastal waters, blue light and green light travel through the water column within a relative ratio that is dynamic and specific to a particular location, depth and time [20]. This varying ratio can however be indicative of water productivity. Blue light is indeed harvested for photosynthesis by phytoplankton in the water column, which facilitates their growth and concentration increase in the environment. Green light decreases faster with depth than blue light, but is not absorbed by phytoplankton [52], and as such, a location with dominantly green ambient light over blue ambient light can be indicative of sustainable food supply higher in the water column. Lancelets are benthic and mobile and there is therefore great interest to be able to locate such an environment without having to swim towards the surface. The ability to have relative sensitivity to both green light and blue light could do just that. Further experiments exposing lancelets to various mixes of ambient blue light and green light intensity would be needed to address this hypothesis.

The similarity of photosensitivity for blue and green light is reflected in our data. Indeed, the number of individual lancelets was only slightly greater for blue when comparing Amphioxus exposed to blue and green environments options, which was associated with a low variance in the data. In contrast, the variance in the data was much greater when comparing other pairs of light environments, like the blue-black and blue-red options. Data interpretation is speculative here, but could include the fact that blue ambient light environment (especially its relative ratio to green light) is associated with food *in situ* (no need to move away) while dark or red environments are not associated with food *in situ* (need to move away and search a more productive environment). However, in our experimental setting, all colored light environments were artificially associated with food, which was certainly an unnatural “conflicting” situation. The hypothesis of colored light governing lancelet spatial distribution is suggested here for the first time, and further experiments are clearly needed to address the interplay between colors of ambient light and food supply.

### Color differentiation in lancelets is associated with different anatomical structures bearing distinct content of photoreceptor molecules

The ambient spectrum of the lancelet *B. floridae*’s native shallow environment (which was within 2 m depth) is dominantly spectrally blue (λ_max_ = 470-510 nm). However, the frontal eye, which has historically been considered the homolog of vertebrate eyes and the main photosensing organ in lancelets showed greatest behavioral photoreactivity to green light (λ_max_ = 540 nm). We know, from the previous section, that green light is critical for the biology of lancelets, and hence the importance of the front eye to be able to detect not the dominant and varying intensity of ambient blue light, but rather the steadier ambient green light that is a reference indicative of depth. As for sensing blue light (aside from the oral cirri, which have not been recognized for their photosensing function before), we showed maximal light absorbance in that spectral range (λ_max_ = 470-480 nm) for the Joseph cells and Hesse organs, confirming their critical function as photosensors as well.

Indeed, the photosensory functions of the frontal eye and the Joseph cells and Hesse organs have been debated for a long time in cephalochordate biology (starting in 1908 [32]). Accordingly, C-opsins 1 and 3 have been identified in the frontal eye [38], with the C-opsin 1 absorbing maximally near 550 nm [53], and the C-opsin 3 near 500 nm [53]. Our observation that the frontal eye shows strongest behavioral reactivity to green light is consistent with the idea that lancelets are more similar to vertebrates in having C-opsins as their primary visual pigments [36,42]. In the Joseph cells and Hesse organs, however, melanopsins are the main photoreceptors found expressed [54], being associated with strong blue light absorbance (λ_max_ = 470 nm; [35,55], while no C-opsins could be detected [38]. Melanopsins transduce blue light into molecular signaling at the basis of induced behaviors [36,54,56]. This validates the perspective that these structures are chordate examples of invertebrate-like photoreceptors [35,36,41,42]. It also implies an anatomical separation of color sensitivity for different biological functions, which is not uncommon in nature where blue and green spectra coexist [57,58,59].

The metapleural folds, pharynx and caudal fin all showed various degrees of photoreactivity to green light, yet it remains to be demonstrated if these body parts contain C-opsins. This possibility however is likely considering that these photopigments can be diffuse through tissues in animal systems [59,60].

The oral cirri also showed greatest reactivity to blue light (λ_max_ = 450 nm) which was unexpected as they have never been reported as sensitive to light before. Although melanopsin could occur there, the oral cirri naturally exhibit very strong fluorescence from innate green fluorescent proteins (GFPs) [60]. GFPs absorb strongly in blue as well (λ_max_ = 480 nm), and this could be related to the photoreactive property we observed in this study, as discussed in a section further below.

### About the ability for the Joseph cells and Hesse organs to sense difference in blue light intensity

We performed spectral absorbance analysis of the Joseph cells and Hesse organs. *In vivo*, these structures are closely collocated in the lancelet body, and have traditionally been treated as functionally related, until recently [35,42]. Our measurements showed similar spectral absorbance between the two photosensing structures; however, the Joseph cells absorbed 2.2 to 2.4 times as much blue light as the Hesse cells. This is counterintuitive to the observation from the literature that the same spectral intensity triggers a stronger physiological response (measured as electric depolarization) in Hesse cells compare to Joseph cells [35]. It is conventionally accepted that the strength of a physiological response is directly related to the number of photoreceptors being stimulated (i.e., the amount of photoreceptor pigment in this case). As such, cells that absorb more light should induce a stronger physiological response. Accordingly, we expected the Hesse cells to absorb more light since they exhibit a stronger photoreaction to a controlled stimulus, in comparison to Joseph cells [35]. We observed the opposite. It could be that the concentration of photoreceptors is different between the Joseph cells and the Hesse cells, or that the Hesse cells have a more efficient activation cascade requiring less light to generate depolarization, and ultimately behavioral response. All these possibilities are possible as observed in vertebrates [61]. Nonetheless, this observation also strongly suggests that the Joseph cells and Hesse organs may have distinct functions in lancelets, for brighter and dimmer environments, respectively. More importantly perhaps, this provides a photosensing framework for lancelets to sense differential intensities of blue light.

### The green fluorescent protein GFP could be associated with photosensing in lancelets

Lancelets are most reactive to blue light stimulation on their oral cirri, which is not recognized as a photosensory organ in the literature. The oral cirri could express melanopsin, although this was not observed by other authors [54]. Our data naturally generates the question of which photoreceptor molecules are present in the oral cirri, which remains unanswered today. In general, we know that a variety of known photosensory pigments are expressed at various levels in the known photosensitive organs of lancelets [35,38,50,54,62]. Some of such pigments, including blue-absorbing opsins, could also occur in the oral cirri, yet this was not specifically addressed in past studies since these structures were not considered for photosensing and only for filter feeding [63,64].

Intriguingly, the oral cirri contain innate Green Fluorescent Proteins (GFPs), as evidenced by their bright green fluorescence [47]. These GFPs absorb strongly in the blue light range [65] and are located densily across the oral cirri that show strong photosensing to blue light. Oral cirri are not traditionally known to contain photosensory pigments. It is therefore possible that GFPs have photosensory functions in the oral cirri, where they appear associated with their neural network [47].

Alternatively, GFPs could be absorbing high-energy damaging light, and thus perform photoprotective functions for the neural network, amongst various possible neurophysiological functions [66]. It is also possible however that the strong fluorescence from the oral cirri could be attractive to plankton, which would facilitate the feeding effort. Such use of fluorescence has been proposed for other fluorescent invertebrates [67,68,69]. In our study, Florida lancelets showed also reactivity to green light when directed on the oral cirri, which is not a wavelength region that is exciting for the fluorescence of GFPs. This suggests that a photoreceptor molecule for green light should be expressed in the oral cirri, which also remains to be identified. Coincidently, the oral cirri of Florida lancelets can also often show red fluorescence, that can be more or less bright across individuals (pers. obs.). This is likely due to a Red Fluorescent Protein (RFP) homologous to laRFP described in the European lancelet [70]. This RFP has an absorbance around 521 nm, which is within the wavelength range of this stimulating green light. As such, it is possible that both the blue-excited GFP and the green-excited RFP present in the oral cirri are acting as simultaneous primary photoreceptors that can stimulate behavioral reaction. This could, even in the absence of any photosensory opsin expression in the oral cirri, explain the high reactivity we observed to both blue and green light in the photoreactivity assays specific to the oral cirri.

It is clear from this study that understanding the photosensing ability of lancelets, which occupy an important evolutionary representation between invertebrates and vertebrates, requires more work and novel considerations [71]. For example, it is only recently in 2024 that Rohde-like cells (neuron-like photoreceptors) were discovered in the tail-tip of Florida lancelet [43]. It is therefore likely that there is much more to learn about photosensing from lancelets, especially with regards to color spectra discrimination.

## Conclusion

The Florida lancelet, *Branchiostoma floridae*, was demonstrated to have the ability to sense spectrally restricted light, and to be especially sensitive to blue light and green light. Photosensitivity and color discrimination are apparently decentralized, in that different organs are sensitive to different color spectra. The frontal eye, recognized as the primary visual organ in lancelets, is sensitive especially to green light, while in contrast, the oral cirri (which are here, for the first time, associated with a photosensing) are sensitive to blue and green light, and the Joseph cells and Hesse organs sensitive to blue light. The combination of these capabilities could help explain the sensory modes through which lancelets respond to their light environments. Analyzing the Joseph cells and Hesse organs provided an interesting perspective that these two juxtaposed photosensing structures absorb different amounts of light, suggesting specialized function for different intensities of light environments. Considering the prevertebrate chordate position of cephalochordates, and the vast knowledge available on its genomic and developmental biology, our research establishes rare ground on which to bridge molecular, cellular, and genetic biology with behavior and ecology to deepen our understanding of the evolution of color sensing in animals. Considering the unique case of GFPs in lancelets, our research also raises interesting questions about the functions of lancelet innate GFPs.

## Acknowledgments

The authors are thankful to Dr. Linda Z. Holland for sharing her extensive expertise in the biology of Amphioxus, and for letting us use specimens from the ongoing breeding culture at Scripps. Many thanks as well to Dr. Michael Latz for the insightful comments and guidance of this work.

## Author contributions

Conceptualization: DDD, EGS

Methodology: EGS, DDD

Investigation: EGS

Visualization: EGS, DDD

Supervision: DDD

Writing—original draft: EGS, DDD

Writing—review & editing: EGS, DDD

## Data and materials availability

All data are available in the main text or the supplementary materials. Raw data are available upon request.

